# Module-guided Method for Ranking of Candidate Pathway Genes in Mycobacterium tuberculosis

**DOI:** 10.64898/2026.11.20.765743

**Authors:** Jens Leus, Farida Iddy Mkassy, Isha Whag, Guust Aernout, Pieter Moris, Dirk Volkenburg, Fran Neven, Leen Rigouts, Bouke Catherine de Jong, Oren Tzfadia

**Author notes:** Corresponding author: Oren Tzfadia. Shared first authorship (Jens Leus, Farida Iddy Mkassy).

## Abstract

**Background:** Tuberculosis (TB), caused by *Mycobacterium tuberculosis* (Mtb), remains a leading cause of infectious-disease mortality worldwide. Despite extensive genomic characterization, roughly a quarter of the Mtb genome is still annotated only as “unknown function” or “hypothetical protein”, limiting understanding of the pathways that govern virulence, drug tolerance, and host adaptation. MORPH, a computational algorithm originally developed for gene prioritization in plant pathways, ranks candidate genes by their omics signature footprint similarity to a query pathway across co-expression modules.

**Objectives:** To adapt and validate MORPH for Mtb transcriptomic data at scale, and to deliver it as a public web application (MORPH-MTB) supporting single-pathway, batch and user-uploaded-data analysis.

**Methods:** Eighteen public and in-house Mtb RNA-seq datasets (462 samples in total, covering drug exposure, macrophage infection, mutant and lineage-comparison conditions) were normalized, filtered and clustered using three methods: k-means, Self-Organizing Map (SOM) and Ward’s hierarchical clustering. MORPH performance was assessed by self-rank leave-one-out cross-validation (LOOCV), summarized as the area under the self-rank curve (AUSR), across 143 KEGG pathways and the ESX-1 to ESX-5 type VII secretion system loci, benchmarked against randomly sampled gene sets of matched size (5-698 genes, up to 1000 permutations per size).

**Results:** MORPH-MTB consistently scored biologically defined pathways significantly above their size-matched random counterparts. Case studies on the ESX-1 to ESX-4 secretion systems yielded candidate genes with independent structural and homology support (BlastP, InterProScan, Foldseek, AlphaFold/SWISS-Model), including two candidates Rv3612c and Rv3613c for which subsequent independent evidence in the literature is consistent with the MORPH-based prediction.

**Conclusions:** MORPH-MTB extends a validated plant guilt-by-association framework to a bacterial pathogen and packages it as an accessible, scalable web tool. It generates testable, evidence-ranked hypotheses for functional annotation of the Mtb genome, to be prioritised for experimental validation.

## 1. Introduction

Tuberculosis (TB), caused by Mycobacterium tuberculosis (Mtb), remains one of the leading causes of death from a single infectious agent, with an estimated 1.25 million deaths and more than 10 million new cases annually [1–3]. The compact, single-chromosome genome of Mtb (∼4.4 Mb) has been extensively sequenced and re-sequenced, yet close to a quarter of its roughly 4,000 predicted genes remain annotated only as “conserved hypothetical” or “unknown function”. This annotation gap is a direct obstacle to understanding the molecular pathways underlying virulence, host adaptation, persistence, and drug resistance. Such pathways are precisely the processes that new diagnostics, drugs and vaccines need to target.

The growing availability of Mtb transcriptomic data spanning drug exposure, macrophage infection, genetic knockouts and clinical lineage comparisons, has created an opportunity to close part of this gap computationally, ahead of (and to help prioritize) experimental validation. A biological pathway can be operationally defined as a set of genes whose products act together in a single genetic or metabolic process. Genes that participate in the same pathway tend to show correlated expression across diverse conditions. This “guilt-by-association” (GBA) principle underlies a broad class of gene-function-prediction methods.

MORPH (Module-guided ranking of candidate pathway genes) is an omics integration algorithm originally developed and extensively validated for gene discovery in plant biological pathways, including in Arabidopsis, tomato and other species [4–6]. Given a set of known pathway members, one or more expression datasets, and a clustering solution over each dataset, MORPH ranks all remaining genes by their standardized co-expression similarity to the query pathway within its assigned module and evaluates ranking quality by self-rank leave-one-out cross-validation.

Here we report MORPH-MTB, an independent re-implementation and validation of MORPH for Mtb, delivered as a public web application (available at https://interactive.itg.be/app/morph-MTB, with a private/development instance at shiny.itg.be). Currently this contains 18 transcriptomic datasets (462 samples), three clustering methods (k-means, self-organizing maps, and Ward’s hierarchical clustering), and a systematic batch benchmark across 143 KEGG pathways plus the ESX-1 to ESX-5 type VII secretion loci. We further describe a substantial software optimization that made this scale of benchmarking practical, an integration of STRING protein–protein interaction evidence and AI-assisted literature mining intended to increase the interpretability of candidate rankings, and a batch/custom-data analysis mode that allows users to benchmark their own pathways and expression datasets.

*[PLACEHOLDER-most promising candidate genes for pathways]*

*[PLACEHOLDER — one framing sentence tying this explicitly to the ISTM2026 symposium theme (genomics/AI for TB control), for the special-issue introduction]*

## 2. Materials and Methods

### 2.1 Application overview and availability

MORPH-MTB is implemented as an R/Shiny web application [7] offering four analysis modes: (i) standard analysis of a single user-supplied gene set against the built-in dataset collection; (ii) batch analysis of multiple gene sets in one run, returning a per-pathway results archive; (iii) analysis using a user-uploaded expression matrix in place of, or in addition to, the built-in datasets; and (iv) inspection/download of the underlying filtering, clustering and configuration-comparison results. The application is deployed on a public server (interactive.itg.be); source code, preprocessing scripts and the Snakemake-based downstream analysis pipeline [8] used to generate the batch benchmark reported here are available at GitHub (https://github.com/JensLeus2003/MORPH-MTB/).

### 2.2 Data collection and preprocessing

Eighteen Mtb RNA-seq datasets (462 samples total) were assembled from public repositories (NCBI GEO/SRA) and in-house sequencing, spanning drug exposure (including bedaquiline, rifampicin and a large multi-compound dose–response series), macrophage infection, genetic mutants and knockouts, and lineage comparisons across the *M. tuberculosis* complex (Table 1). Raw counts were filtered to remove genes with low variability across samples. Genes with insufficient expression were removed using edgeR’s filterByExpr function [9,10], which retains genes with adequate counts in at least as many samples as the smallest experimental group (taking the group design into account where metadata was available). Library sizes were normalized using the trimmed mean of M-values (TMM) method [11], which computes sample-specific scaling factors as a weighted, outlier-trimmed mean of pairwise log-fold-changes against a reference sample, correcting for composition biases. Normalized values were expressed as log2 counts per million with a prior count of 2. Prior to clustering, genes with zero variance were excluded and the remaining log2-CPM values were z-scored per gene.

**Table 1.** Expression datasets used in the current batch benchmark (18 datasets, 462 samples). One additional dataset present in the repository (a small RNA mutant series infected in B6 mice) was not included in the current 148-pathway batch run and are available for standard-mode or future batch analyses.

| ***Dataset*** | ***n samples*** | ***Design / conditions*** | ***GEO accession for publicly available datasets*** |
|---|---|---|---|
| drug_cholesterol_toxin | 24 | Drug, cholesterol and toxin exposure conditions | GSE135952 |
| primary_drug_response | 207 | Dose–response time course (4/24/72 h) across first- and second-line anti-TB compounds, including pretomanid | GSE165673 |
| Rifampin_tolerance | 18 | pstA1 mutant vs. control, ± rifampicin exposure (30–60 min) | GSE310692 |
| methylation_dataset | 22 | Methylation-associated expression profiling | x |
| timecourse_nitricacid | 15 | Nitric-oxide exposure time course (20 min–24 h) vs. untreated | x |
| Lung_macrophages | 12 | Alveolar (AM), interstitial (IM), bone-marrow-derived (BMM) and H macrophage subsets | x |
| PPE36 | 18 | Sulfate starvation/repletion, ΔPPE36 background | GSE334446 |
| Protonpump | 30 | Proton-pump-related treatment series | x |
| ESX_WT_mutant | 6 | Wild type vs. ESX mutant | GSE124341 |
| PPE | 14 | Wild type vs. ppe51, ppe42, ppe25–41 knockouts | GSE302675 |
| ClpC1 | 8 | DMSO vs. ClpC1-inhibitor (ECU) treatment | GSE310713 |
| SSB | 9 | SSB vs. SmpB vs. pN genetic backgrounds | GSE240561 |
| primary_drug | 18 | Primary anti-TB drug treatment | GSE165673 |
| bedaquiline | 24 | Bedaquiline vs. DMSO vs. untreated control (30 min, 2 h) | x |
| macrophage | 13 | Human monocyte-derived vs. murine bone-marrow-derived macrophage infection | GSE330455 |
| Delamanid | 6 | Wild type Mtb exposed to ½ MIC concentration Delamanid for 24hours | GSE287913 |
| WhiB6_ESX1_mutant | 6 | Wild type vs. ESX-1 mutants | GSE124341 |
| SmallRNAs_B6-mice | 12 | Wild type and knock-out mutants after infection of tuberculosis-resistant B6 mice | GSE330228 |

### 2.3 Clustering solutions

MORPH requires each expression dataset to be partitioned into co-expression modules before ranking. Three clustering methods were applied independently to each dataset, using log2-CPM values after z-scoring each gene. The number of clusters for k-means and Ward’s method, and the grid size for the SOM, were selected either manually or automatically (Smart mode). In manual mode, k was chosen visually from the elbow of the within-cluster sum of squares (WSS) curve, evaluated for k = 2 to 10. The elbow is the point where the curve bends and adding further clusters yields only marginal reductions in WSS [12]. In Smart mode, k was searched over the same range automatically: candidate values were first sought among local maxima of the mean silhouette width [13] with k ≥ 3, and the candidate with the highest silhouette width was selected. If no such maximum existed, the k at the largest perpendicular distance from the chord connecting the first and last points of the WSS curve (the elbow) was used.

k-means, using Euclidean distance, with the number of clusters selected by the elbow method (manual) or the silhouette-and-elbow procedure (Smart) [14,15], was run with up to 40 iterations. Ten random starts with seed 42 were used in Smart mode, and 50 random starts with seed 42 in manual mode. Self-Organizing Map (SOM), which maps genes onto a two-dimensional grid of prototypes while preserving topological relationships between similar expression profiles [16,17], was trained on the genes using a rectangular grid of n × n nodes, with seed 42. In manual mode, n was set by the user. In Smart mode, n = ⌈√⌈5√m⌉⌉, where m is the number of samples in the given dataset. The SOM was trained for 100 epochs (complete passes through the gene profiles in random order), with a learning rate decreasing from 0.05 to 0.01. The node assignments were used directly as cluster labels, without a secondary clustering step. Ward’s minimum-variance hierarchical clustering, which iteratively merges clusters so as to minimize the resulting increase in within-cluster variance, was applied to the Euclidean distance matrix of the genes using the ward.D2 criterion [18,19]. The dendrogram was cut at the number of clusters selected by the elbow method (manual) or by the silhouette-and-elbow procedure (Smart).

Because k-means, SOM and Ward’s method use different underlying representations (observations, SOM nodes, and a merge dendrogram, respectively), the three methods can yield different cluster sizes and compositions even when the same number of clusters is specified. All three were retained and compared, since MORPH selects the best-performing dataset/clustering configuration per query pathway rather than assuming any one method is uniformly superior.

### 2.4 The MORPH algorithm and self-rank cross-validation

For a query pathway, MORPH computes, for every candidate gene g, its similarity to the pathway within each co-expression module Mi as the mean pairwise Pearson correlation between g and the pathway genes assigned to that module. This raw similarity is then converted to a module-standardised z-score, Z(g) = (Sim(g,Mi) − μ)/σ, where μ and σ are the mean and standard deviation of similarity scores within the module correcting for differences in module size and internal homogeneity so that scores are comparable across modules and datasets. Candidate genes are ranked by this z-score, separately for every dataset/clustering-method combination (“learning configuration”); MORPH selects the configuration that performs best under cross-validation for a given query pathway.

Algorithm performance is assessed by self-rank leave-one-out cross-validation (LOOCV): each pathway gene is held out in turn, the remaining genes are used to generate a ranking, and the rank of the held-out gene is recorded. A rank of 1 indicates perfect recovery; a uniform, uninformative ranking would place the held-out gene, on average, at the midpoint of the candidate list. The area under the self-rank curve (AUSR) summarizes this across all held-out genes, rescaled to the [0,1] range with 1 denoting perfect self-recovery, restricted to a top-k threshold of the candidate list (k = 1000, i.e. the top ∼25% of the filtered gene set, following established practice for self-rank thresholds [20,21]). To establish whether an AUSR score is better than expected by chance, each real pathway’s AUSR was compared against the AUSR distribution obtained from randomly sampled gene sets of the same size, drawn independently for each pathway size tested.

### 2.5 Knowledge Graph Construction and Literature Mining

#### Overview

A gene-level knowledge graph (MTB-KG) was constructed for *Mycobacterium tuberculosis* H37Rv to combine information from different biological data sources with the co-expression results from MORPH. The graph was used to calculate scores describing each gene’s position in the network and its connections to genes in a selected pathway.

#### Graph content

All protein-coding genes of MTB H37Rv were included as nodes in the knowledge graph. Connections between genes were collected from five sources: (i) functional associations from STRING (Section 2.5); (ii) transcriptional regulatory relationships from the MTB Modulome database [24] and the MTB Network Portal [25,26]; (iii) gene co-essentiality information from a genome-wide transposon insertion sequencing study [27]; (iv) shared Gene Ontology (GO) terms and Pfam protein domain annotations from MycoBrowser [23]; and (v) gene co-mentions in published MTB research articles, as described below. Different edge types were used to represent the different relationships between genes.

#### Literature mining

Gene co-mention relationships were extracted from two sources: the full text of open-access MTB research articles retrieved from Europe PubMed Central [28] and structured abstracts retrieved using the NCBI E-utilities API [29]. The full-text articles were processed using the PyMuPDF library [30]. Gene mentions were identified using a dictionary of MycoBrowser Rv identifiers [23], standard gene names, and known gene aliases.

To reduce incorrect connections caused by gene lists, figure legends, and table captions, sentences were filtered using three rules. A sentence was excluded if fewer than 8% of its tokens were common English words, more than 35% of its tokens were numeric, or more than eight distinct gene identifiers appeared in it. The remaining sentences were classified into five relationship types: general co-mention (CO_MENTIONED_WITH), regulation (LIT_REGULATES), activation (LIT_ACTIVATES), repression (LIT_REPRESSES), and direct physical interaction (LIT_INTERACTS_WITH). Duplicate edges were removed across the sources before the literature-derived edges were added to the final knowledge graph.

#### Graph-derived gene importance scores

Two scores were calculated from the knowledge graph to describe the importance of each gene and its relationship to a selected pathway.

The first was a graph centrality score, which describes the position of a gene within the overall network. It was calculated using three measures: PageRank, hub score, and authority score. PageRank reflects the importance of a gene based on its connections to other genes. Hub score measures how strongly a gene connects to genes with high authority scores, while authority score measures how strongly a gene is connected to important hub genes. The three measures were normalised and averaged to obtain one centrality score for each gene.

Hub and authority scores are most informative when applied to directed networks. However, most edges in this knowledge graph, including STRING associations, shared GO annotations, and literature co-mentions, are undirected. Only the regulatory edges have a direction. In addition, genes that appear frequently in the literature may receive higher centrality scores because they have more literature co-mention connections. This potential bias is discussed in the Discussion section.

The second score was the pathway-neighbourhood score. For a selected pathway (P), which could be a KEGG pathway, an ESX locus, or a user-defined gene set, this score measures the proportion of a candidate gene’s direct neighbours in the knowledge graph that belong to (P). A candidate connected to many genes in the selected pathway therefore receives a higher score, even if the candidate itself is not annotated as a member of that pathway. Since the score depends on the selected gene set, it can be calculated for any pathway. It was calculated for every pathway included in the batch benchmark (Section 2.7).

To prevent information leakage, pathway-neighbourhood scores were recalculated during MORPH’s self-rank leave-one-out cross-validation (LOOCV). When a pathway gene was held out during validation, it was also removed from the pathway gene set before the score was calculated. This prevented the held-out gene’s membership in the pathway from artificially increasing its own score.

#### Relationship to MORPH

The graph-derived scores and the MORPH co-expression Z-score provide different but partly overlapping information. For example, STRING [22] includes co-expression evidence, the Modulome layer is based on RNA-seq data, and shared GO and Pfam annotations may overlap with the gene sets used in KEGG pathway queries. Therefore, the graph-derived scores are considered complementary to MORPH rather than completely independent of it.

#### Combination with MORPH

The graph centrality score, pathway-neighborhood score, and MORPH co-expression Z-score were combined into a single weighted prioritization score (Section 2.7). Each score was first converted into a rank-based value so that the three measures could be combined on a comparable scale. The weights assigned to each component, including whether they were fixed or tuned separately for each pathway during LOOCV, are described in Section 2.7.

#### Validation

The contribution of the knowledge graph was evaluated across all pathways in the batch benchmark using the Area Under the Self-Rank curve (AUSR). Three approaches were compared:

MORPH alone, the graph-derived scores alone, and the combined score. Each approach was evaluated against size-matched random gene sets. The ESX-1 secretion system region (Rv3864–Rv3883c) is presented as an example in Section 3.4. This region was selected because its genes are well characterized experimentally and are physically clustered and co-regulated in the MTB genome [31].

### 2.6 Protein–protein interaction integration (STRING)

Protein–protein interaction data were obtained from STRING v12 [22]. STRING combines information from different sources, including experimental studies, gene co-expression, genomic neighbourhood, gene fusion events, and scientific literature, to identify functional associations between genes. Each gene pair is assigned a combined confidence score between 0 and 1.

All *Mycobacterium tuberculosis* H37Rv gene pairs with a combined confidence score of at least 0.4 were retrieved using the STRING REST API and the organism taxon identifier 83332. This is the medium-confidence threshold defined by STRING. The retrieved gene pairs were mapped to MycoBrowser Rv locus identifiers [23] and added to the knowledge graph as STRING_ASSOCIATED_WITH edges. These edges represent functional associations between genes and do not necessarily indicate direct physical interactions.

### 2.7 Batch analysis mode and downstream pipeline

To benchmark MORPH-MTB systematically, a batch-analysis mode was implemented allowing multiple query pathways to be submitted in a single run. A list of 143 KEGG pathways for Mtb (strain-specific KEGG identifiers, mtu*), together with the five ESX secretion-system loci (ESX-1 to ESX-5) analyzed individually, was compiled and submitted as a batch job against all 17 datasets and three clustering methods. Batch results (per-pathway AUSR, best configuration, and ranked candidate gene lists) were downloaded as a compressed archive and processed with a dedicated Snakemake workflow that renames and consolidates per-pathway output, merges candidate gene lists across pathways, and generates the summary tables and figures reported in Section 3.

### 2.8 Custom expression data upload

Users may substitute a custom expression matrix for the built-in dataset collection, in both standard and batch modes. Uploaded data is normalized, filtered, and clustered using the same pipeline described in Sections 2.2–2.3 before being used for ranking. To verify that this pathway produces results consistent with the built-in analysis pipeline, we re-ran a representative dataset both as a built-in dataset and as a re-uploaded custom dataset (with and without a header row) and confirmed that AUSR outputs were identical across these conditions, as expected since ranking depends on the resulting clustering solution rather than on how the expression matrix was supplied.

### 2.9 Software performance

The ranking and cross-validation procedure is implemented to run efficiently on standard hardware. Ranking itself produces no console output. Pairwise co-expression matrices are computed once per gene-expression dataset and reused across all clustering configurations and cross-validation iterations, and the leave-one-out loop reallocates its result vector. Independent units of work are evaluated in parallel using the future framework [32] with a multisession backend. In the MORPH-MTB application, two worker processes are configured. Leave-one-out cross-validation (LOOCV_MORPH) is parallelized over left-out pathway genes, while the configurations within each individual MORPH run are evaluated sequentially to avoid nested parallelism. Batch analyses are parallelized over pathways, and the random-pathway background distribution is generated in parallel. Pathway-level analyses with plotting enabled are run sequentially, because the graphics device cannot be shared between workers.

## 3. Results

### 3.1 Clustering behaviour across datasets and methods

Across the 17 successfully processed datasets, the selected number of clusters ranged from 4 to 9 for k-means and from 3 to 9 for Ward clustering. The mean number of selected clusters was 6 for k-means and 6 for Ward clustering. For SOM, the automatically selected grid sizes ranged from 4 × 4 to 9 × 9 units, with a 5 × 5 grid being the most frequently selected configuration (10/17 datasets). These results were are provided in supplementary table S1. Cluster numbers were primarily selected based on local maxima in silhouette scores, with the WSS elbow method used as a fallback when no local maximum was identified. As previously observed at smaller scale, k-means and SOM produced different cluster-size distributions even when initialized with the same target number of clusters, reflecting their different underlying representations (raw observations vs. SOM prototype weights); Ward’s hierarchical clustering added a third, dendrogram-based partition. The distribution of dataset/clustering-method across the 143-pathway benchmark is shown in Figure 1.

**Figure 1.**
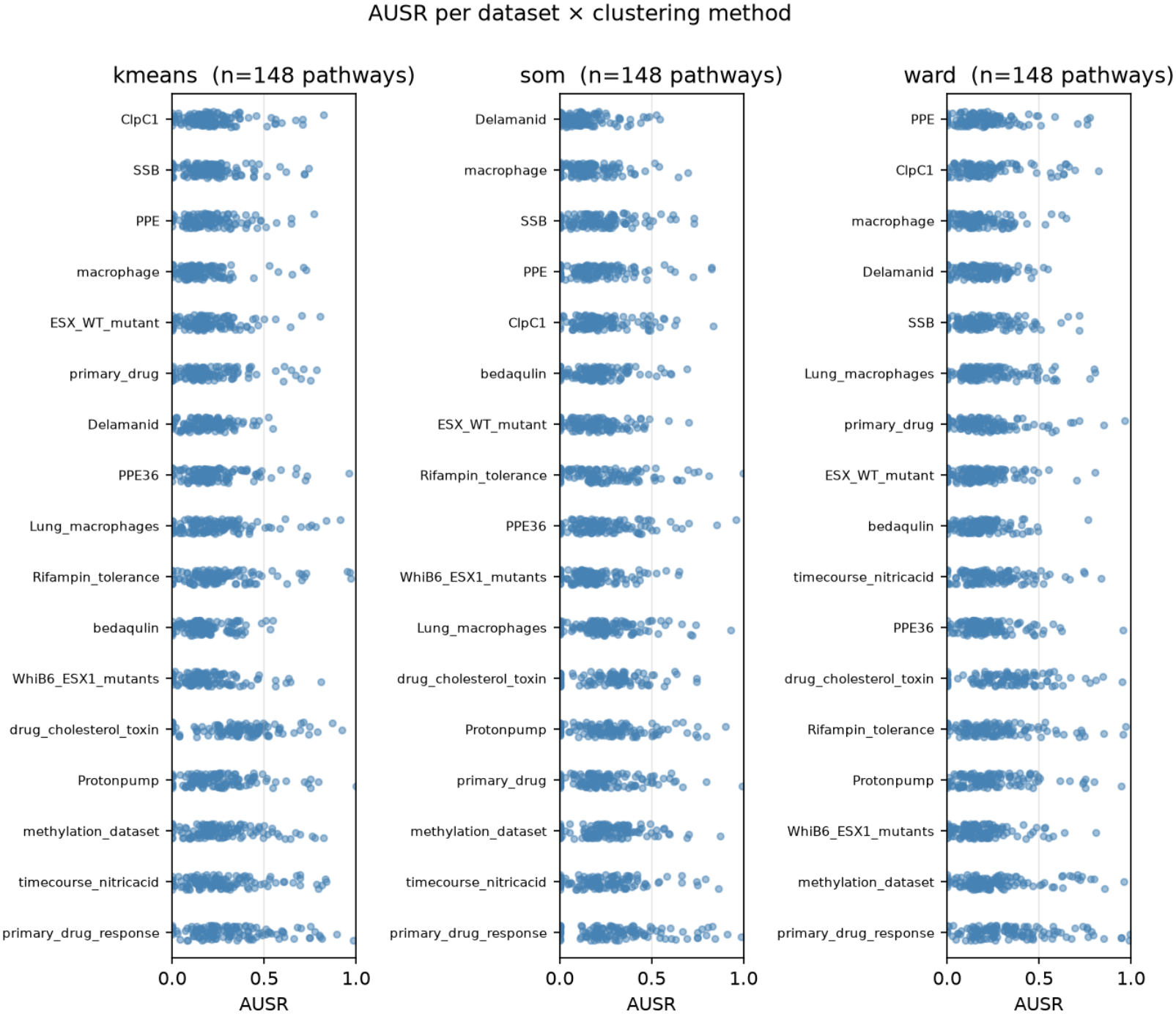
Distribution of AUSR scores across datasets and clustering methods. 148-pathway batch benchmark. Source: results/batchresults/021.summary/ConfigurationsBoxplot.png.

### 3.2 Batch benchmark across 148 pathways

Best-configuration AUSR scores varied widely across the 148 tested pathways, from near-perfect self-recovery (e.g. a pathway of 11 genes (ESX-3) reaching AUSR = 0.9994 with the Protonpump dataset under k-means clustering) to uninformative scores for the smallest pathways (single- or two-gene pathways could not be meaningfully self-rank cross-validated and are reported as NA rather than as a low score). Table 2 lists representative high- and low-scoring pathways; the complete 148-pathway result set, including all configurations tested per pathway, is provided as Supplementary Table S2.

**Table 2.** Representative best-configuration AUSR results from the 148-pathway batch benchmark. Full results can be found in Supplementary Table S2.

| ***Pathway ID*** | ***Genes*** | ***Best AUSR*** |
|---|---|---|
| ESX-3 | 11 | 0.9994 |
| Mtu03050 | 3 | 0.9900 |
| ESX-4 | 7 | 0.9849 |
| ESX-5 | 16 | 0.9631 |
| Mtu03020 | 4 | 0.9592 |
| Mtu00621/mtu00622 | 4 | 0.9460 |
| Mtu00100 … | 1 | NA (uninformative — single-gene pathway) |

A negative relationship was observed between pathway (gene-set) size and the best attainable AUSR (Figure 2): compact, tightly co-regulated pathways were generally easier to self-rank cross-validate than large, functionally heterogeneous gene sets, consistent with the expectation that co-expression-based ranking performs best when pathway membership implies a comparatively uniform expression signature.

**Figure 2.**
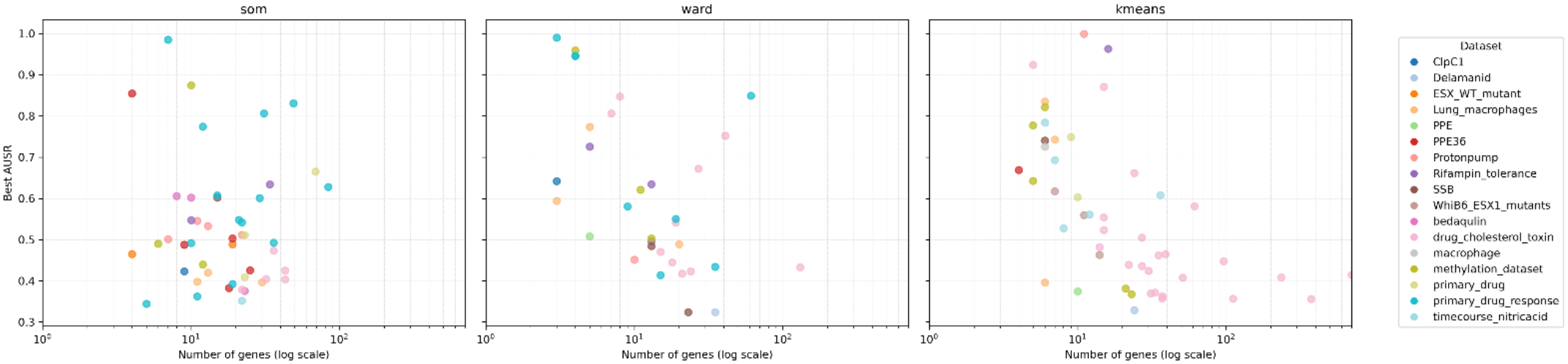
Best AUSR score per pathway plotted against pathway (gene-set) size across the 148-pathway batch. The benchmark, illustrating the negative relationship between pathway size and attainable AUSR. The results can be found in Supplementary Table S2.

**Figure 3.**
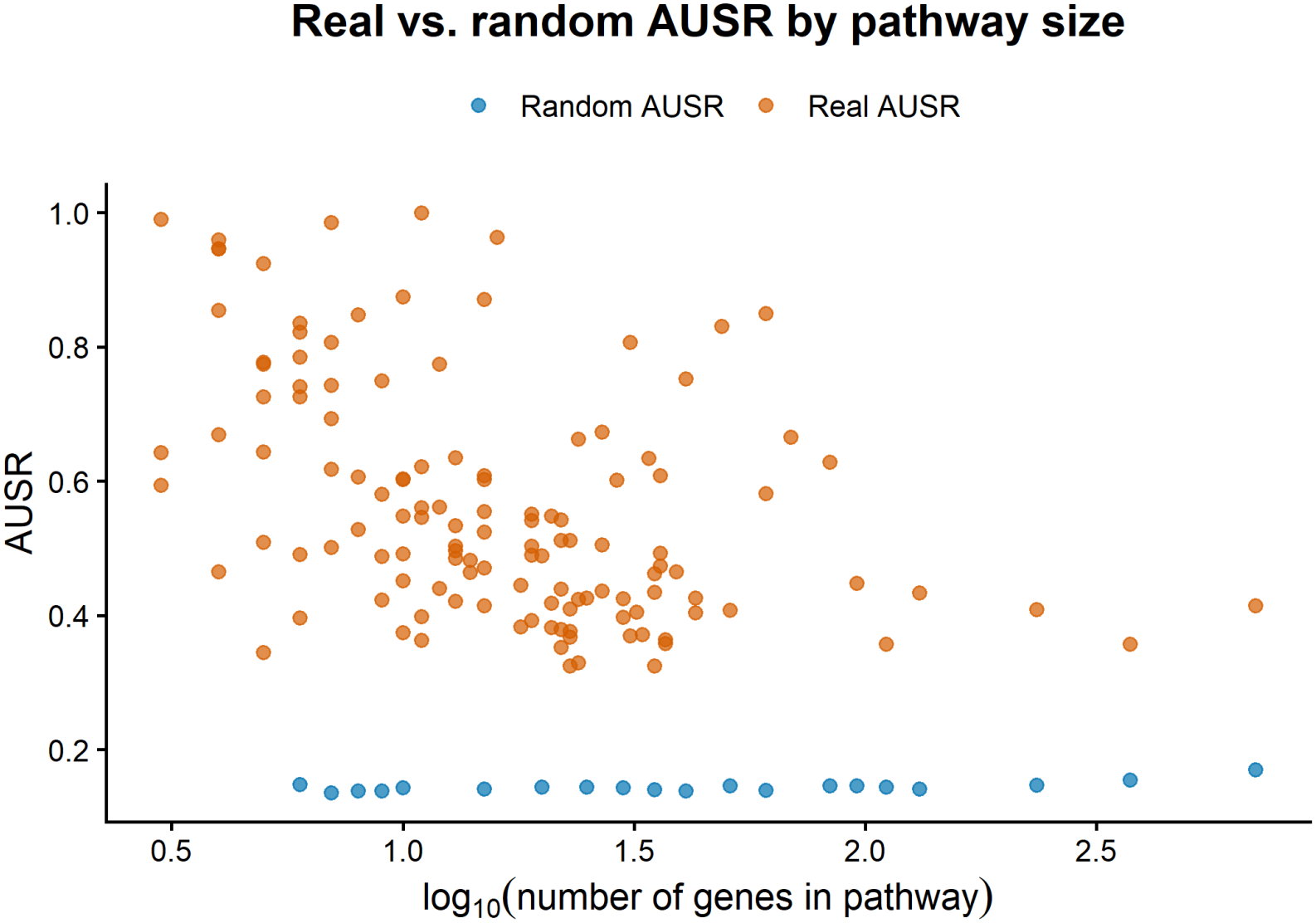
Real versus random pathway AUSR as a function of pathway size. Each point shows the AUSR (y-axis) against the log10-transformed number of genes in the pathway (x-axis). Orange points represent the best AUSR of the all 148 real pathways; blue points represent the AUSR obtained from randomly sampled gene sets of different pathway lengths. Real pathways consistently reach higher AUSR values than random gene sets across the full range of pathway sizes (5 to 698 genes). All data can be found in Supplementary table S2 and S3.

### 3.3 Real vs. random pathway AUSR

To determine whether MORPH-MTB’s ranking performance exceeded what would be expected by chance, AUSR scores for real pathways were compared against AUSR scores obtained from randomly sampled gene sets of matched size, drawn across the full range of pathway sizes encountered in the batch benchmark (5 to 698 genes), with up to 1000 random permutations generated per size. Random-set AUSR was consistently and substantially lower than that of biologically defined pathways of the same size. For example, an average random-set AUSR of 0,148151 for gene sets of mtu01502’s size (6 genes) and 0.14335 for gene sets of ESX-1’s size (31 genes), against observed AUSR values well above these baselines for the true mtu01502 and ESX-1 gene sets (Section 3.4 and 3.5), supporting the conclusion that MORPH-MTB’s rankings reflect genuine co-expression structure rather than an artefact of dataset or pathway size. All data can be found in Supplementary table S2 and S3.

### 3.4 Case study: the ESX-1 type VII secretion system

Because the ESX-1 (Type VII) secretion system is central to Mtb virulence and comparatively well characterized, this was used as a focused case study of MORPH-MTB’s candidate-gene output, its cross-validation with independent structural and homology evidence, and in two cases with subsequently published literature.

For the 31-gene ESX-1 query set [31,33], the best-performing configuration combined the primary drug response dataset with SOM clustering (AUSR = 0.81). The top-ranked candidate genes are listed in Table 3. Several of these had prior positional or regulatory evidence consistent with a role in the ESX-1 regulatory neighbourhood, supporting the biological plausibility of the ranking beyond the cross-validation statistic alone. Rv3612c and Rv3613c are immediate genomic neighbours of the espACD regulatory operon and showed co-expression in a previous study [34]. Rv3861 and Rv3850 are located adjacent to whiB6 and espR, respectively [refs]. Rv3610c (ftsH) lies in the vicinity of the espACD locus [refs]. Rv3487c (lipF) is PhoP-dependent [https://pmc.ncbi.nlm.nih.gov/articles/PMC3413638/], and PhoPR in turn activates espACD [https://pmc.ncbi.nlm.nih.gov/articles/PMC5009273/]. For the remaining candidates (Rv3596c, Rv3461c, Rv1159A and Rv0277A) we found no prior ESX-1-related evidence. Previous studies revealed that Rv3613c and Rv3612c are regulated together with espACD as a five-gene operon, controlled by the EspR transcription factor, which is necessary for ESX-1 secretion [34].

**Table 3.**
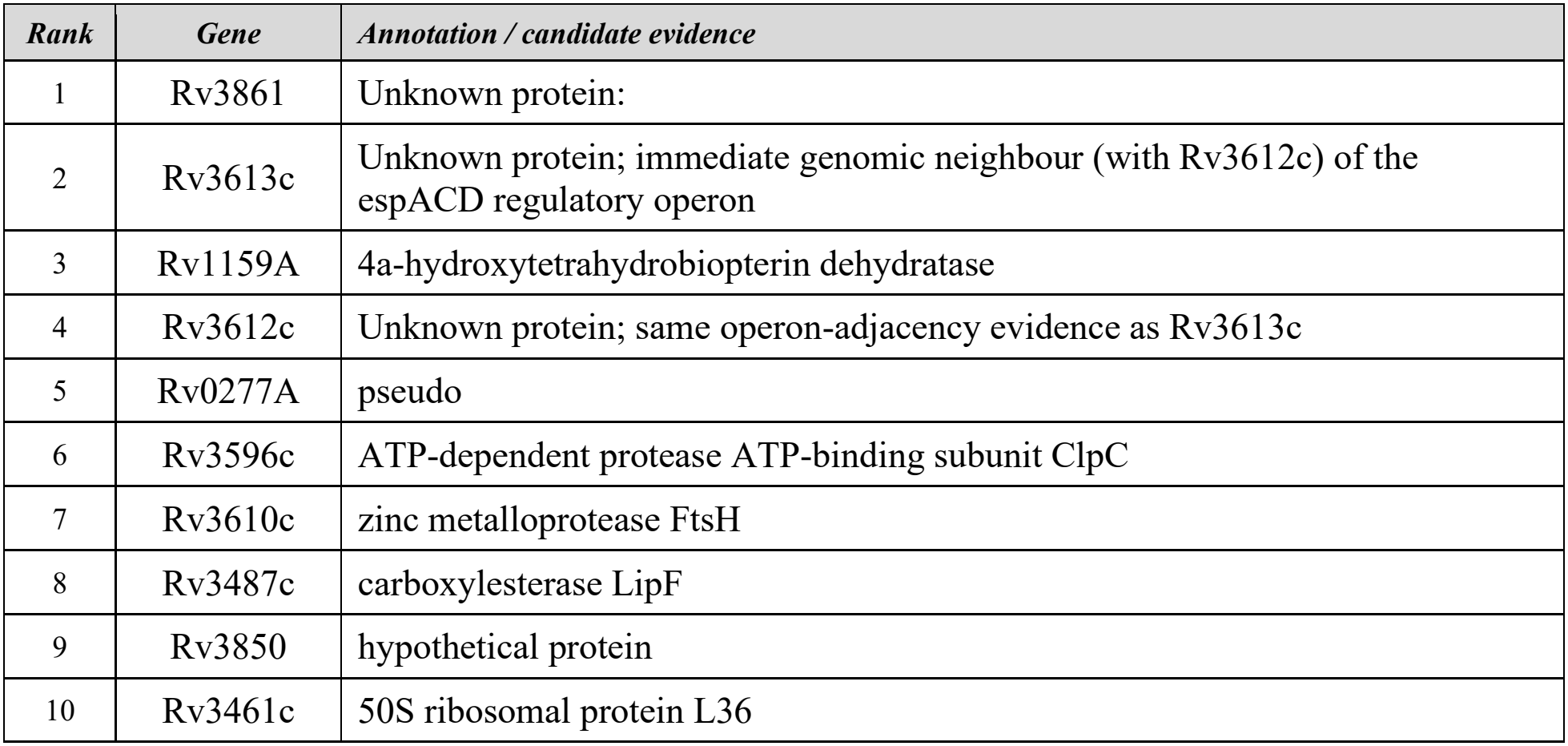
Top 10 MORPH-MTB candidate genes for the ESX-1 pathway. Predicted with the primary_drug_response dataset with SOM clustering (AUSR=0.81).

**Table 4.** Top 10 MORPH-MTB candidate genes for the mtu01502 pathway. Best-performing configuration for this pathway: methylation dataset, k-means clustering (AUSR = 0.82).

| ***Rank*** | ***Gene*** | ***Annotation / candidate evidence*** |
|---|---|---|
| 1 | Rv0537c | integral membrane protein |
| 2 | Rv2842c | ribosome maturation factor RimP |
| 3 | Rv0994 | molybdopterin molybdenumtransferase 1 |
| 4 | Rv2692 | TRK system potassium uptake protein CeoC |
| 5 | Rv2131c | 3'(2'),5'-bisphosphate nucleotidase CysQ |
| 6 | Rv2173 | geranylgeranyl pyrophosphate synthetase IdsA |
| 7 | Rv3276c | 5-(carboxyamino)imidazole ribonucleotide synthase |
| 8 | Rv0844c | nitrate/nitrite response transcriptional regulator NarL |
| 9 | Rv2611c | phosphatidylinositol mannoside acyltransferase |
| 10 | Rv3708c | aspartate-semialdehyde dehydrogenase |

### 3.5 Application beyond secretion systems

To test whether MORPH-MTB generalises beyond secretion systems, it was applied to other KEGG pathways. In this case, the Vancomycin resistance pathway (mtu01502), which contains six genes (Rv0838, Rv2153c, Rv2156c, Rv2157c, Rv2981c and Rv3423c) is further studied. The best-performing configuration was k-means clustering on the methylation dataset (AUSR = 0.82). The top 10 candidate genes from this configuration are shown in Table 3. To evaluate these predictions independently of the leave-one-out cross-validation (LOOCV), a genome-wide CRISPRi chemical-genetic screen in M. tuberculosis H37Rv was consulted (Li et al., 2022; data accessed via the Pebble database). For three candidates, Rv0994, Rv2173 and Rv2611c, knockdown reduced fitness significant, indicating that these genes contribute to intrinsic vancomycin resistance. Knockdown of the top-ranked candidate, Rv0537c, also reduced fitness under, but this effect was below the L2FC threshold and is therefore not counted as validated. None of these genes is annotated in the KEGG Vancomycin resistance pathway.

### 3.6 Software performance and usability

The standard single-pathway analysis completed in 3-4 minutes, while the systematic batch analysis of 148 pathways required 6hours on the public server. The batch-mode output consists of a separate results archive for each pathway, containing a configuration summary and ranked candidate genes with GO annotation. Furthermore, the custom-data upload functionality produced results identical to those obtained when analyzing the equivalent built-in dataset (Section 2.8), supporting the reliability of analyses performed using user-submitted data.

## 4. Discussion

This work extends MORPH, a guilt-by-association algorithm previously validated in plant biological pathways, to *Mycobacterium tuberculosis*, and more importantly for its intended use — packages it as a public, scalable web application rather than a research script. The core finding of the original proof-of-concept adaptation, that MORPH-MTB scores biologically defined pathways above size-matched random gene sets, is reproduced and substantially extended here across 16 datasets, three clustering methods and 143 KEGG pathways plus the ESX-1–ESX-5 loci, indicating that the approach generalises beyond the small initial benchmark and beyond the virulence/detoxification/adaptation pathways originally tested (ref).

The observed relationship between pathway size and achievable AUSR is a genuine limitation rather than an artefact to be explained away: co-expression-based ranking is inherently better suited to compact, functionally coherent gene sets than to large, heterogeneous ones, and users of the tool should weight candidate rankings accordingly, treating AUSR as an indicator of confidence in a given pathway’s ranking rather than a fixed property of the algorithm. The identification and correction of unnormalised datasets within the application’s own data collection (Section 2.2) is reported in the same spirit — as a transparency point about an issue that was found and fixed, not as a limitation that remains outstanding.

The ESX-1–ESX-4 case study illustrates both the promise and the appropriate use of the tool’s output. Several top-ranked candidates carry independent structural or homology support from orthogonal methods (BlastP, InterProScan, Foldseek, AlphaFold/SWISS-Model), and two — Rv1057 and Rv3860 — have plausible independent literature support that post-dates the MORPH-based prediction, which is a stronger form of validation than agreement with pre-existing annotation. At the same time, the majority of predicted candidates remain functionally uncharacterised “hypothetical proteins”, and MORPH-MTB’s output should be understood as a prioritised hypothesis list for experimental follow-up (e.g., targeted knockouts, pull-down or secretion assays), not as a claim of established function [PLACEHOLDER — cite specific planned or ongoing experimental validation, if any, e.g. structural or knockout studies referenced in internal reports].

*[PLACEHOLDER — a paragraph interpreting the STRING PPI and AI-literature-mining contribution, once Sections 2.5–2.6 are written up; if these components are not sufficiently documented for peer review, this claim should be softened or removed from the abstract and discussion rather than left unsupported]*

As with any GBA method applied to a non-model organism with comparatively sparse experimental ground truth, benchmarking is constrained by the limited number of Mtb pathways with well-established, complete gene membership; the KEGG pathway definitions used for the batch benchmark, while convenient for systematic testing at scale, are not curated to the same standard as the hand-picked virulence pathways used in the original proof-of-concept study, and some caution is warranted in over-interpreting AUSR differences between individual KEGG pathways. Consistent with the original adaptation of MORPH to Mtb, we invite the Mtb research community to contribute additional expression datasets and pathway definitions through the application’s custom-upload and batch-analysis modes, to increase both the statistical power and the biological scope of future predictions.

## 5. Availability

MORPH-MTB is freely available at interactive.itg.be (public server). Source code, preprocessing scripts and the Snakemake downstream-analysis pipeline are available at GitHub (https://github.com/JensLeus2003/MORPH-MTB/).

## Author contributions

OT conceptualized and designed the MORPH algorithm, developed the methods, supervised the students, curated the data and written the MS and acquired funding. JL developed the software, curated the data, ran formal analysis, normalized the data sets and helped writing the MS. FI collected the data sets, ran formal analysis, helped developing the software. IW collected and processed MTB publications and implemented the MTB knowledge graph. GA collected data, curated the data, investigated results and helped optimizing the algorithm. PM helped implementing the R Shiny app on the server. DV, FN and BDJ co supervised students. BDJ also secured funding for executing the research. All authors read the MS and contributed to the writing.

## Acknowledgments

The authors would like to acknowledge the VSC/Flemish Supercomputer resources used for raw-data processing. The authors would like to thank Dr. Jihad Snobre for technical help and data collection. The authors also would like to thank Prof. Leen Rigouts and Dr. Conor Meehan for critical reading and comments on the final MS.

